# Acute Interleukin-22 signaling in enterocytes suppresses dietary fat absorption

**DOI:** 10.64898/2026.12.10.768190

**Authors:** Yajing Gao, John P Kennelly, Emily Whang, Xu Xiao, Liujuan Cui, Kelsey E Jarrett, Alexander H Bedard, Rui Li, Alessandra Ferrari, Lea Farkouh, Danielle H Cho, Martin G Martin, Thomas Q de Aguiar Vallim, Peter Tontonoz

## Abstract

Type-3 immune cells are major immunomodulators of intestinal physiology, host defense, and autoinflammatory pathogenesis. Growing evidence has linked these cells to systemic metabolic homeostasis. However, the mechanistic basis and target cell types that account for this metabolic control remain poorly defined. Here we systematically examine the effect of signature type-3 immune-associated cytokines on dietary long-chain fatty acid (FA) uptake. We show that administration of IL-22, but not IL-17A/F or IL-10, potently reduced FA absorption in the small intestine. Conversely, both acute and chronic reduction of IL-22 increased dietary FA uptake. Lineage-tracing showed that mature, absorptive enterocytes were the primary responders to IL-22, and IL-22 was sufficient to directly suppress FA uptake and reesterification in isolated enteroids. In enterocytes, IL-22 globally suppressed the PPAR-associated lipid uptake, processing, and storage programs, but inhibition of FA uptake was independent of intestinal CD36. Finally, we show that prophylactic agonism of PPARα restored dietary FA uptake capacity in IL-22-treated mice. These findings demonstrate that rapid and direct IL-22 signaling to mature enterocytes mediates immune regulation of nutrient absorption and suggest that PPARα might be targeted therapeutically in type-3 immune dysfunction.

## Introduction

The small intestine is the main organ for dietary nutrient absorption and also harbors the largest and most complex immune population in the body. Mounting evidence links gastrointestinal immune imbalances to the risk of metabolic disorders [1]. However, our understanding of the molecular and cellular basis of immune crosstalk with intestinal nutrient metabolism remains incomplete. Triglycerides (TGs) constitute up to 90% of dietary lipids. Dietary TGs are solubilized into micelles containing bile salts and phospholipids, and hydrolyzed into free fatty acids (FAs) and monoacylglycerides (MAGs) by lipases in the proximal small intestinal lumen [2]. FA- and MAG-containing micelles are subsequently taken up by mature absorptive enterocytes located on upper small intestinal villi [2]. It has been proposed that CD36 promotes the receptor-mediated uptake and transfer of FAs into the enterocytes. However, genetic studies suggest that dietary FAs uptake occurs predominantly by passive diffusion rather than via specific transporters [3, 4]. Absorbed FAs are rapidly reesterified back to TGs by a chain of synthesis enzymes including Acyl-CoA Synthetases (ACSLs), monoacylglycerol O-acyltransferases (MOGATs), and diacylglycerol O-acyltransferases (DGATs). Resynthesized TGs are either assembled into chylomicrons to be secreted into lymphatics or channeled to be stored in cytoplasmic lipid droplets [2–5].

Lipids absorbed into the enterocytes regulate intestinal metabolic gene expression by activating nuclear receptors, including peroxisome proliferator-activated receptors (PPAR)s, Liver X Receptors (LXRs), and the Farnesoid X Receptor (FXR). PPARα, PPARδ, and PPARγ are expressed at distinct levels across the two dimensions of the intestinal tract. PPARγ is predominantly expressed in the proximal large intestine and is relatively low in the small intestine [6]. Within the small intestine, PPARδ is ubiquitously expressed along the proximodistal axis [7], but is most abundant in crypts and the villus base [8]. PPARα expression is highest in the duodenum and jejunum and concentrated at the villus tip [9]. Intestinal PPAR target genes include TG synthesis enzymes and core lipid droplet proteins [9]. Accordingly, PPARα supports FA absorption, as indicated by reduced postprandial TG accumulation in the small intestine in PPARα deficient mice. Conversely, intestinal lipid droplet accumulation is observed in PPARα-overexpressing animals [10–12], By comparison, PPARδ has been shown to mediate nutrient-sensitive stem cell proliferation and appears to be protective against excessive neutral lipid accumulation in enterocytes [8, 13–16].

In healthy individuals, dietary fat absorption is highly efficient [17–19]. This remarkable capacity is a major driver of modern over-nutrition. It is becoming increasingly evident that the rate of intestinal fat absorption can vary in response to physiological fluctuations. Microenvironmental factors within the intestinal tract, such as immunological, microbial, hormonal, and neuronal alterations, are associated with mal- or over-nutrition [20, 21]. Indeed, nutritional disruption is a common systemic consequence of gut inflammation and dysbiosis [20, 22]. A prominent feature of the intestinal immune system at homeostasis is the high abundance of type-3 immune cells, including T helper-17 (Th17) cells, innate lymphoid cell type-3 (ILC3), and γδT cells. Beyond their classical roles in inflammatory pathology and host defense, these type-3 cells are increasingly recognized for sustaining homeostatic intestinal health [23]. They actively maintain tissue tolerance, microbial balance, epithelial integrity, and crucially regulate the most core gut function: nutrient absorption.

Interleukin (IL)-22 is a highly pleiotropic cytokine produced by type-3 immune cells, that exerts diverse functions across tissue- and cell-types. Induction of IL-22 requires microbial and xenobiotic ligands and thus its production is a sensitive responder to environmental and dietary changes [24–27]. In the small intestinal epithelium, the most well-known functions of IL-22 relate to host-defense. It acts on secretory cell types such as Paneth cells and goblet cells to stimulate the production of mucus and anti-microbial factors [28–31], and it promotes tissue repair by inducing intestinal stem cell proliferation and preventing DNA damage [32, 33]. Interestingly, IL-22-deficient animals are highly susceptible to diet-induced obesity and systemic fat accumulation [34, 35]. Chronically increasing circulating IL-22 levels conversely lowers postprandial lipid accumulation in intestine, blood, and liver [36–38]. Thus, there has been substantial interest in engineering IL-22 biologics for obesity and fatty liver diseases despite the fact that the mechanistic basis of these observations is poorly defined. Tissue-specific deletion of the IL-22 receptor pinpointed the intestine as the organ responsible for postprandial metabolic effects of IL-22 [36, 39]. However, the specific cellular target of IL-22 in the gut is undefined. It has been proposed that its metabolic benefits arise from drastic remodeling of intestinal cellular landscape or commensal structure. Additionally, pathogenic dysbiosis and disrupted barrier integrity have been observed in IL-22-deficient animals [40], further complicating the identification of direct mechanistic links between IL-22 signaling and intestinal lipid absorption. Whether IL-22 specifically targets the absorptive function of mature enterocytes has not been directly examined. Furthermore, the signaling networks underlying the metabolic effects of IL-22 are incompletely understood.

Here, we address these long-standing questions by combining in vivo nutrient tracing and pharmacology with reductionist genetic models and organoids systems. We show that IL-22 signals directly to mature absorptive enterocytes and rapidly blocks dietary FA uptake by suppressing the PPARα-mediated lipid metabolic program.

## Results

### IL-22, but not IL-10 or IL-17, inhibits dietary fat absorption in the small intestine

We and others have found that aberrant activation of small intestinal type-3 immune cells, including Th17 cells, ILC3s, and γδT cells, results in reduced FA absorption, largely through the production of IL-22 [36–38, 41, 42]. Other type-3 cytokines such as IL-17A and IL-17F have also been implicated in intestinal uptake of dietary nutrients [42]. However, a comprehensive analysis of the contribution of these cytokines to FA uptake and processing is lacking. Interrogation of published single-cell RNA-seq data [15] indicated that IL-22 receptor subunits (*Il22ra1*, *Il10rb*) are co-expressed in goblet cells, intestinal stem cells (ISCs), and transient amplifying (TA) cells, consistent with the known function of IL-22 in supporting mucin and anti-microbial protein production and in stimulating progenitor proliferation [28, 32, 33, 43] (**Figure 1A**). Interestingly, *Il22ra1* and *Il10rb* are also expressed on differentiated enterocytes at comparable levels. In contrast, IL-17 receptor subunits (*Il17ra* and *Il17rc*) showed widespread expression along the villi-crypt axis (**Figure 1A**). Thus, it remains unclear whether the paracrine metabolic effects of type-3 cytokines stem from effects on progenitor, secretory, or mature enterocyte lineages.

**Figure 1.**
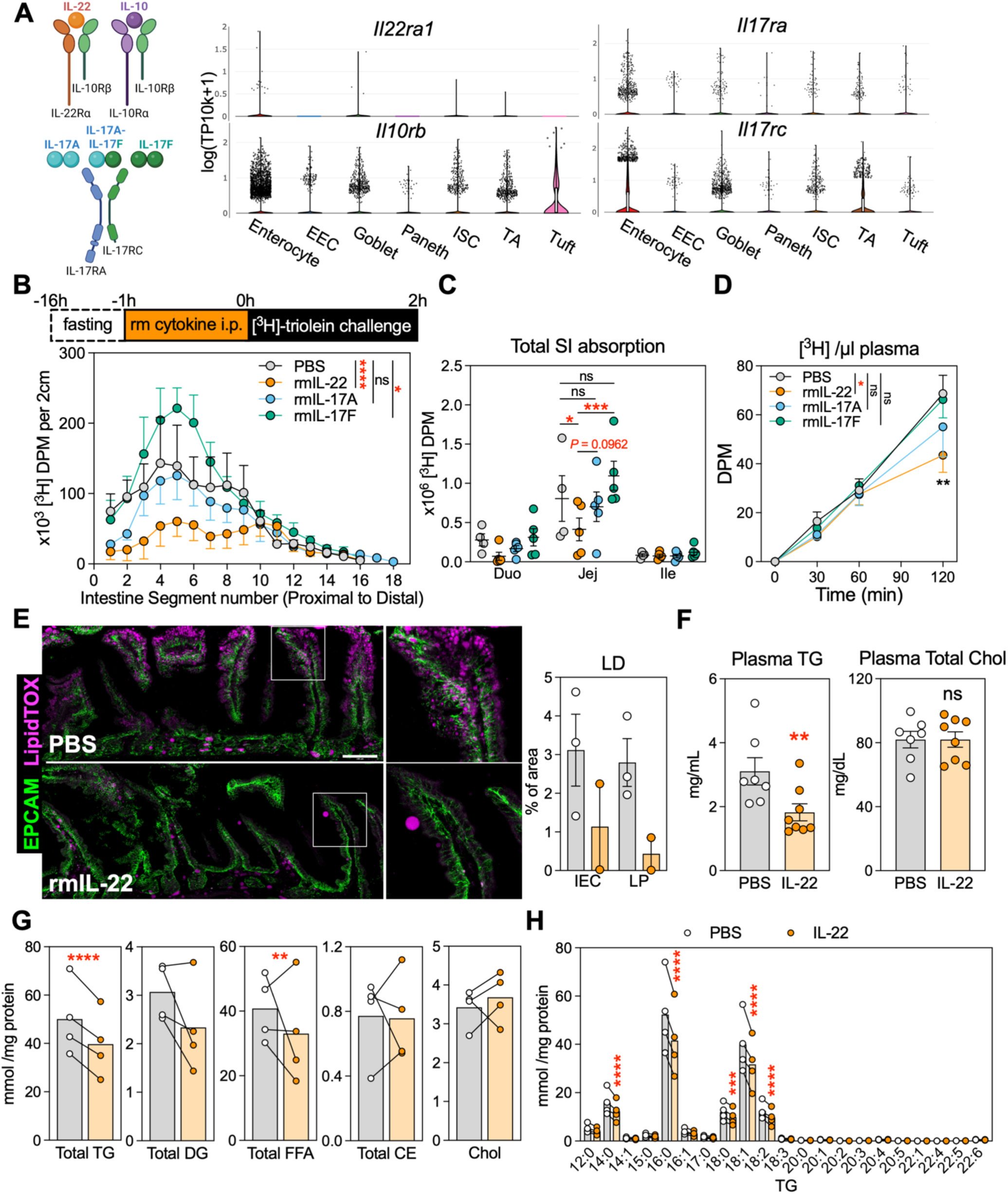
Acute action of IL-22, but not IL-17 family members, inhibits dietary fatty acid absorption. **(A)** Schematics of type-3 cytokine receptors and shared co-receptors and their single-cell expression levels in small intestine epithelial types, data reanalyzed from previously published single-cell RNA-seq (GSE334093) [15]. **(B)** Distribution of radioactivity in small intestine (SI) segments of wild-type mice after an oral challenge of olive oil containing [^3^H]-triolein for 2 h. Mice were intraperitoneally (IP) injected with PBS or 1.5 μg recombinant mouse (rm) IL-22, IL-17A, or IL-17F 1 h before triolein challenge. n = 4-5 mice /group. **(C)** Total radioactivity in the SI from experiments in **(B)**. n = 4-5 mice /group. **(D)** Kinetics of [^3^H] radioactivity in the plasma of mice treated as in **(B)**. n = 5-6 mice /group. **(E)** Confocal microscopy images (18-20 μm maximum intensity projection) of jejunal sections showing neutral lipid storage (magenta, stained by LipidTOX dye) in wild-type mice after an oral challenge of olive oil for 2 h. Mice were IP injected with PBS or 1.5 μg IL-22 1 h before olive oil challenge. Scale bar: 100 μm. Representative of n = 2-3 mice /group. Quantification of LD area on the right. **(F)** Measurement of Triglycerides (TG) and total cholesterol (Chol) in blood plasma of wild-type mice after an oral challenge of olive oil for 2 h. Mice were IP injected with PBS or 1.5 μg IL-22 1 h before olive oil challenge. n = 7-8 mice /group. **(G)** Quantifications of total triglycerides (TG), diacylglycerols (DG), free fatty acids (FFA), cholesteryl esters (CE), and free cholesterol (Chol) in SI epithelial scrapings. Mice were fasted for 16 h and intraperitoneally injected with Vehicle (PBS) or 1.5 μg recombinant mouse IL-22 at 1 h before refeeding a Western Diet for 2 h. Lipid classes were measured by shotgun lipidomics. n = 4 mice /group. **(H)** Quantification of triglyceride species from SI epithelial scrapings from the same experiment as in **(G)**. Lipid species were measured by shotgun lipidomics. n = 4 mice /group. Data are mean ± s.e.m. Statistical methods: (B), unpaired two-way ANOVA with Sidak’s correction; (C), Fisher’s LSD test; (D), (G), (H), paired two-way ANOVA with Sidak’s correction [Significance in (G) was generated from comparison across all lipid classes, paired with co-housed littermate]; (F), Welch’s t-test. ns, p>0.05; *p<0.05; **p<0.01; ***p<0.001; ****p<0.0001.

We set out to examine the relationship between individual type-3 cytokines and dietary FA absorption using an established tracing method [41, 44, 45]. Fasting wild-type mice were first treated intraperitoneally with 1.5 μg of recombinant IL-22, IL-17A, or IL-17F per mouse. 1 h after cytokine administration, mice were gavaged with [^3^H]-triolein (18:1) and [^3^H] abundance in the blood plasma was monitored over time. The uptake of [^3^H] in small intestinal segments, heart and liver was determined 2 h post gavage. Consistent with our prior results [41], IL-22 administration suppressed intestinal 18:1 FA absorption across the length of duodenum and jejunum, and reduced the appearance of [^3^H] in the circulation (**Figure 1B-D**). On the contrary, mice treated with IL-17A and IL-17F showed comparable 18:1 FA absorption to vehicle-treated control mice (**Figure 1B-D**). Thus, IL-22, but not other type-3 cytokines, acutely suppresses dietary long-chain fatty acids [LCFA (18:1)] absorption.

IL-22 belongs to the IL-10 cytokine family, and the heterodimeric IL-22 and IL-10 receptors share a common receptor chain, IL-10Rβ. The IL-10Rα chain is also expressed in enterocytes (**Figure S1A**), and IL-10 is known to act on intestinal epithelial cells (IECs) to maintain stem cell renewal [46]. Nevertheless, acute administration of IL-10 had no impact on small intestinal uptake of [^3^H]-triolein or [^3^H] accumulation in blood plasma, in contrast to IL-22 which suppressed [^3^H] appearance in the intestine and blood compared to vehicle control, as expected (**Figure S1B-C**). Accordingly, we observed a consistent reduction of [^3^H] uptake into the heart and liver of mice injected with IL-22 (**Figure S1D**). To rule out the contribution of IL-22 on peripheral tissues that could alter the kinetics of [^3^H]-triolein flux, we blocked peripheral tissue uptake by poloxamer-407, a lipoprotein lipase inhibitor. Injection of rmIL-22, but not other cytokines, induced prolonged inhibition of [^3^H] accumulation in blood plasma (**Figure S1E**).

Next, we visualized postprandial neutral lipid accumulation in the jejunum of mice after olive oil gavage. IL-22 administration profoundly reduced lipid droplet size and abundance in the villi (**Figure 1E**). These data suggest that IL-22-induced malabsorption likely resulted from impaired FA uptake and accumulation in the proximal enterocytes. Consistent with the [^3^H] tracing results, plasma total TG, but not plasma total cholesterol, were reduced following IL-22 administration (**Figure 1F**). To determine whether acute IL-22 elevation also reduced fat absorption in mice fed a high-fat, high-cholesterol diet, we challenged PBS- or IL-22-injected mice with a standard Western diet (0.15% cholesterol, 40 kcal% fat). Lipidomics analysis of jejunal epithelial scrapings showed a pronounced reduction of total fatty acids and triglycerides (TG), with the most notable decreases occurring in species containing the major dietary FAs, 16:0 and 18:1 (**Figure 1G-H, S1F-G**). By contrast, cholesteryl esters (CE) and non-esterified cholesterol were comparable (**Figure 1G and S1H**). No discernible differences were observed in other lipid classes (**Figure S1I**). Thus, acute IL-22 elevation reduces the capacity of the small intestine to absorb dietary FAs, but not dietary cholesterol.

Chronic IL-22 signaling in the liver or pancreas has been shown to alter the expression of bile acid secretion or pancreatic lipase genes [47–50], which could in turn impair dietary FA uptake. However, acute IL-22 treatment did not alter the hepatic expression levels of bile acid transporter *Bsep*, rate-limiting bile acid synthetic enzyme *Cyp7a1* and *Cyp27a1*, nor the pancreatic expression levels of pancreatic triglyceride lipase (*Pnlip*) or colipase (*Clps*) (**Figure S2A**). Alternatively, IL-22 has been suggested to inhibit lipid intake and hepatic steatosis via reducing absorptive enterocyte differentiation and increasing IEC progenitors. However, at this acute time point, we did not observe any expression changes in markers of progenitor proliferation (*Ki67*, *Lgr5*) or markers of Paneth or Goblet cell lineages (*Lyz1*, *Muc2*). Acute IL-22 administration also minimally changed gross villi-crypt morphology, OLFM4^+^ crypts (denoting stem cell lineage), or villi polarization based on the F-actin pattern (**Figure S2B-C**). Together, these data indicate that IL-22 specifically reduces the uptake of dietary FAs into the small intestine epithelium, a property unique among its related cytokines.

### Acute and chronic IL-22 reduction enhances dietary fat absorption

Homeostatic IL-22 production in the small intestine is a result of microbial colonization and stimulation of various immune cells, including, Th17, γδT cells, and ILC3s. Given that an increase in IL-22 levels suppresses FA absorption and that *Il22*-deficient animals are susceptible to diet-induced obesity [35], we tested whether inhibition of homeostatic IL-22 was sufficient to increase dietary FA uptake. We first utilized a mouse genetic model, in which the first exon of *Il22* was replaced with a *Cre* recombinase sequence [51], resulting in global deletion of IL-22 in CD4^+^ T cells and CD90^+^ non-T cells (including ILCs) (**Figure S3A-B**). Whole-body IL-22 deficiency also reduced the expression of canonical IL-22R targets, *Reg3b* and *Reg3g*. IL-22-deficient mice also had lower mRNA levels of Paneth or Goblet cell lineage markers, *Lyz1* and *Muc2*, and modestly lower mRNA levels of progenitor proliferation markers *Ki67* and *Lgr5* (**Figure 2A**). These data are consistent with the reported functions of IL-22 in shaping long-term intestinal architecture and antimicrobial defenses. Interestingly, *Il22*^-/-^ mice exhibited a marked increase in [^3^H]-Triolein uptake compared to co-housed *Il22*^+/-^ littermates (**Figure 2B-C**). [^3^H] accumulation in blood plasma was also increased in *Il22*^-/-^ compared to *Il22*^+/-^ mice (**Figure 2D**). Tissue uptake in the liver, but not the heart, was higher in *Il22*^-/-^ compared to *Il22*^+/-^ mice (**Figure 2E**). Thus, chronic reduction of IL-22 increases LCFA (18:1) uptake into the small intestinal epithelium.

**Figure 2.**
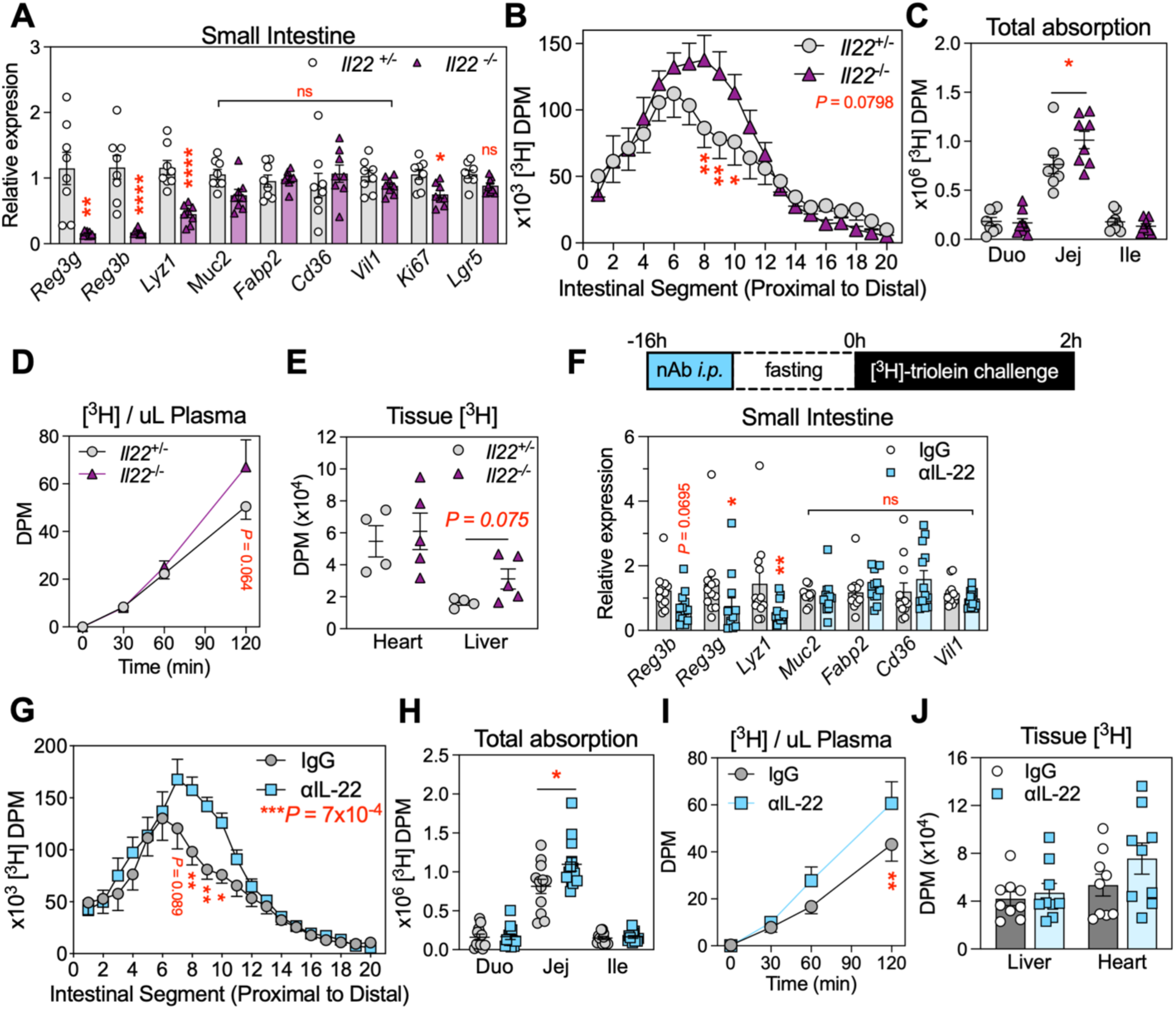
Temporal and chronic IL-22 reduction increase dietary FA absorption. **(A)** Relative gene expression in small intestines from *Il22*^+/-^ or *Il22*^-/-^ mice, measured by qRT-PCR. n = 8 mice /genotype. **(B)** Distribution of radioactivity in small intestine (SI) segments from *Il22*^+/-^ or *Il22*^-/-^ mice after an oral challenge of olive oil containing [^3^H]-triolein for 2 h. n = 8 mice /genotype. **(C)** Total radioactivity in the SI from experiments in **(B)**. n = 8 mice /genotype. **(D)** Kinetics of [^3^H] radioactivity in the plasma of mice as treated in **(B)**. n = 8 mice /genotype. **(E)** Radioactivity in the heart and liver from mice as treated in **(B)**. n = 8 mice /genotype. **(F)** Relative gene expression in small intestines from wild-type mice treated with 250 μg Isotype IgG or anti-IL-22 neutralizing antibodies 16 h before [^3^H]-triolein challenge for 2 h, measured by qRT-PCR. n = 12-13 mice /group. **(G)** Distribution of radioactivity in small intestine (SI) segments from mice as treated in **(F)**. n = 12-13 mice /group. **(H)** Total radioactivity in the SI from experiments in **(G)**. n = 12-13 mice /group. **(I)** Kinetics of [^3^H] radioactivity in the plasma of mice as treated in **(F)**. n = 12-13 mice /group. **(J)** Radioactivity in the heart and liver from mice as treated in **(F)**. n = 12-13 mice /group. Data are mean ± s.e.m. Statistical methods: (A), (F), Multiple unpaired t-test with Holm-Sidak’s correction; (B), (C), (G), (H), unpaired two-way ANOVA with Sidak’s correction; (D), (I), paired two-way ANOVA with Sidak’s correction; (E), (J), Student’s t-test. ns, p>0.05; *p<0.05; **p<0.01; ***p<0.001; ****p<0.0001.

To distinguish the effects of chronic epithelial remodeling seen in *Il22*^-/-^ mice from the rapid effect of IL-22 on FA absorption, we acutely blocked IL-22 using a neutralizing antibody (αIL-22) in WT animals. αIL-22 decreased *Reg3b*, *Reg3g, Lyz1* expression compared to IgG-treated controls, but *Muc2* expression was largely preserved (**Figure 2F**). Thus, short-term IL-22 neutralization was sufficient to reduce antimicrobial products but appeared insufficient to alter epithelial lineage gene expression. αIL-22 increased jejunal uptake of [^3^H]-triolein and its release into blood plasma (**Figure 2G-I**), but did not alter tissue [^3^H] uptake (**Figure 2J**). Taken together, these results suggest that IL-22 can affect FA absorption independently of its effects on intestinal cellular composition or microbiome. Furthermore, the decreased FA uptake, as well as the reduction of total DGs and TGs within the intestinal epithelium, suggest that IL-22 acts on the initial steps of FA entry and processing.

### Adult mature enterocytes are responsive to IL-22

We next sought to understand whether IL-22 acts directly on the mature absorptive enterocytes. *Il10rb* is ubiquitously expressed in intestinal epithelial cell types, while the expression of *Il22ra1* is restricted to enterocytes, goblet cells, and multipotent progenitors (**Figure 1A**). Immunofluorescent staining of jejunal sections showed abundant IL-22R1 located in villi-tip enterocytes and exclusively at the basolateral membrane (**Figure 3A**). To dissect the distribution of *Il22ra1* in the crypt:villus and the proximodistal axis, we performed crude fractionation of villus to crypt epithelial cells from duodenum, jejunum, and ileum of WT mice (**Figure S4A**). IL-22R1 expression was found in all three intestinal segments, with the highest level found in ileal crypt cells, correlating with higher IL-22 production from ileal immune cells (**Figure 3B**). Jejunal villi also showed an abundant IL-22R1 level and *Il22ra1* expression that was comparable with the crypt fraction (**Figure 3B-C**). Interestingly, in fractionated cells, feeding suppressed *Il22ra1* expression in crypt and lower villus fractions but not in the villus tip (**Figure 3C**). Thus, jejunal villus tip enterocytes express IL-22R subunits and therefore can presumably respond to IL-22 signals.

**Figure 3.**
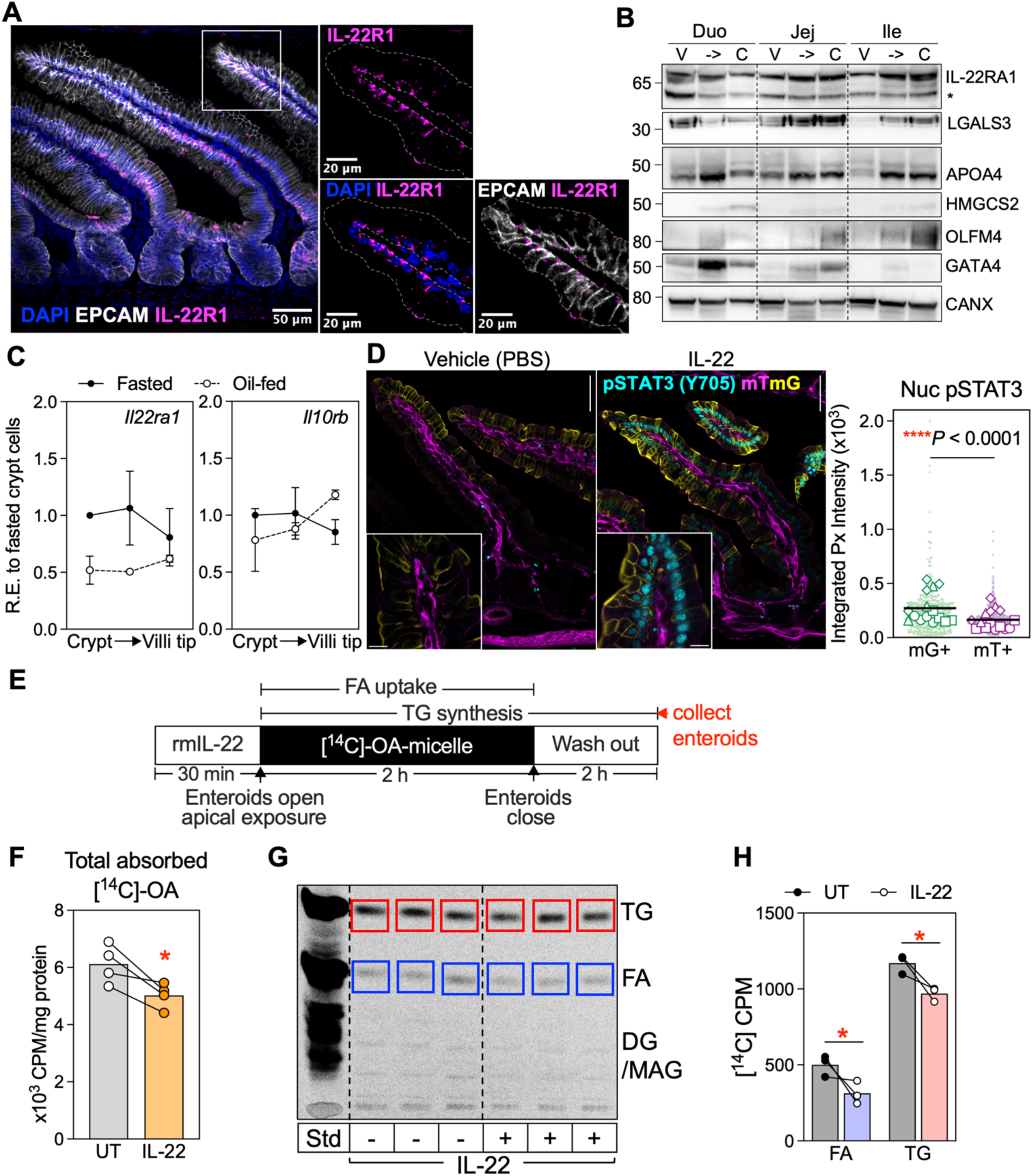
Adult mature enterocytes are metabolically responsive to IL-22. **(A)** Immunofluorescence of jejunum cross-sections from wild-type mice, showing EPCAM (white), DAPI nuclear stain (blue), and IL-22R1 (magenta). The inlays show villus tips at a higher magnification. Scale bar: 50 μm; Inlays scale bar: 20 μm. **(B)** Western blot analysis of enriched fractions of villus tip to crypt epithelial cells. Mice were fed *ad libitum*. CANX was used as the loading control. **(C)** Quantitative RT-PCR analysis of enriched fractions of villus tip to crypt epithelial cells. Mice were either fasted for 16 h or fasted and gavaged with olive oil for 2 h. n = 3 mice /group. **(D)** Immunofluorescence of jejunum cross-sections from *Alpi*^CreERT^; *ROSA^mT/mG^* mice induced with tamoxifen, showing phospho-STAT3 (Tyr 705) (cyan), mtdTomato (magenta), and mGFP (yellow). Mice were fasted for 16 h and IP injected with PBS or 1.5 μg IL-22 for 1 h. Nuclear pSTAT3 intensity in mGFP (mG)^+^ or mtdTomato (mT)^+^ enterocytes was quantified on the right. Small dots represent individual nuclei. Large dots represent a randomly imaged view and individual animals are represented by shape. n = 4 mice /group. **(E)** Schematic graph of fatty acid (FA) uptake and radiolabeled tracing assay in mature enteroids. OA, oleic acid; TG, Triglycerides. **(F)** Total [^14^C]-oleic acid (OA) uptake in wild-type enteroids, normalized to protein inputs. Enteroids were pre-treated with PBS or 100 ng/mL IL-22 for 30 minutes before being treated with [^14^C]- OA-containing micelles as shown in **(E)**. n = 4 enteroid lines. **(G)** [^14^C]-OA uptake and incorporation into neutral lipids in wild-type enteroids as treated in **(E)**. Lipid species from equal protein inputs were separated by thin-layer chromatography (TLC) and [^14^C] signal was visualized by phosphor-screen. n = 3 enteroid lines. **(H)** Quantification of [^14^C] signal from FA and TG bands isolated from the TLC plate in **(G)**. n = 3 enteroid lines. Data are mean ± s.e.m. Statistical methods: (D), Welch’s t-test; (F), (H), Paired Student’s t-test. *p<0.05; ****p<0.0001.

To further delineate the spatial distribution of enterocyte-intrinsic IL-22R signaling, we performed lineage-tracing of mature absorptive enterocytes using *Alpi*^CreERT^; mT/mG mice. Tamoxifen-mediated Cre induction converted the ubiquitous mTomato (mT) expression to specific mGFP (mG) labeling in *Alpi*-expressing absorptive enterocytes (**Figure S4B**). The distribution of mG^+^ cells appeared to correspond with regions with high lipid absorptive activity; they were highly concentrated in the upper villi, and their frequency drastically reduced in the ileum compared to duodenum and jejunum (**Figure S4B**). To quantify IL-22R activity in mG^+^mT^-^ versus mG^-^mT^+^ enterocytes, we utilized a machine-learning based automated segmentation and classification pipeline, combined with immunofluorescent staining of phosphorylated STAT3 (pSTAT3 Tyrosine 705) downstream of IL-22R signaling (**Figure S4C**). Intraperitoneal administration of IL-22 for 1 h induced pSTAT3 in the nuclei of IECs. Surprisingly, we observed a gradient of pSTAT3 staining, with the highest occurring in villus tip enterocytes (**Figure 3D**). mG^+^ enterocytes exhibited notably higher nuclear pSTAT3 compared to mT^+^ enterocytes (**Figure 3D**), suggesting that the mature enterocytes located at the villi-tip are first responders to IL-22 and thus their absorptive activity could be particularly sensitive to fluctuations in IL-22 levels.

To test if inhibition of FA absorption by IL-22 was due to direct effects on mature enterocytes and was independent of effects on other IEC lineages or other organs, we examined FA uptake in an intestinal organoid model. Mouse organoid lines were generated from jejunal crypts and terminally programmed into the mature enterocyte lineage (enteroids) by including the notch activator Valproic acid and Wnt inhibitor IWP-2 (IV), in addition to the standard differentiation cocktail of EGF, Noggin and R-spondin-1 (ENR) [52]. Compared to ENR alone, ENR+IV enteroids profoundly increased the expression of genes involved in neutral lipid and cholesterol absorption (*Mttp, Cidec, Plin2, Dgat2, Npc1l1, Gramd1a-c*) and suppressed the intestinal stem cell lineage marker *Lgr5* (**Figure S4D**). We next established an enteroid absorption model to trace dietary FA absorption *in vitro* (**Figure 3E**). Basolateral-out enteroids were first exposed to IL-22, and then mechanically opened to expose the apical surface before loading with [^14^C]-oleic acids (OA)-containing mixed micelles. Enteroids were then washed out before measurement of [^14^C]-OA and [^14^C]-OA-containing neutral lipids. Total [^14^C] signal was reduced in IL-22-treated enteroids after 4 h of tracing (**Figure 3F**). Similar to the *in vivo* lipidomics results (**Figure 1G**), both [^14^C]-OA uptake and incorporation into TG were reduced by acute IL-22 treatment (**Figure 3G-H**). Therefore, IL-22 acts rapidly and directly on mature absorptive enterocytes to suppress their capacity to uptake and process dietary LCFA (18:1).

### IL-22 suppresses dietary FA absorption independent of intestinal CD36

Previous studies have noted that intestinal *Cd36* expression correlates with IL-22 levels and is influenced by the frequency and activity of type-3 cell types and microbiome composition [36, 38, 53]. It has been proposed that CD36 is responsible for IL-22-induced metabolic changes. We found that acute IL-22 administration had marginal effects on *Cd36* levels (**Figure 4A**). Furthermore, genetic or acute IL-22 reduction did not alter *Cd36* expression (**Figure 2A and 2F**). To investigate the involvement of IEC CD36 in IL-22-driven lipid malabsorption, we generated mice with tamoxifen-inducible, IEC-specific deletion of *Cd36* [*Villin*^CreERT^; *Cd36*^F/F^ (I-CD36 KO)]. Tamoxifen administration to adult I-CD36 KO mice efficiently depleted *Cd36* in the jejunum, but not in the liver, compared to tamoxifen-treated control *Cd36*^F/F^ (I-WT) mice (**Figure 4A and S5A**). We also did not observe any difference in body weight (**Figure S5B**), small intestinal length (**Figure S5C**), or expression of select lineage and tight-junction markers (**Figure 4B**) between I-WT and I-CD36 KO mice after tamoxifen administration. These findings are consistent with prior observations that IEC-specific CD36-deficient mice do not present with gut leakage or overt inflammation [54]. Jejunum from I-CD36 KO mice showed no significant reduction in the expression of lipid handling genes such as *Ppara* and *Acsl3* (**Figure S5D**). We next performed [^3^H]-triolein uptake assays in combination with acute administration of IL-22 or vehicle. I-WT and I-CD36 KO mice showed similar IL-22R response based on *Reg3b* and *Reg3g* induction (**Figure 4B**). IL-22 potently suppressed intestinal [^3^H]-triolein uptake in both I-WT and I-CD36 KO mice and the magnitude of suppression was similar between genotypes (**Figure 4C**). In vehicle-treated animals, we also observed no difference in segmental [^3^H]-triolein absorption or total absorption (**Figure 4C-D**). In blood plasma, IL-22 similarly inhibited the appearance of [^3^H] in I-WT or I-CD36 KO animals (**Figure 4E**). Interestingly, vehicle-treated I-KO animals showed greater accumulation of [^3^H] in the blood at 2 h compared to I-WT mice (**Figure 4E**). Furthermore, [^3^H] signals in heart and liver tissues were similarly reduced by IL-22 treatment regardless of genotype (**Figure 4F**).

**Figure 4.**
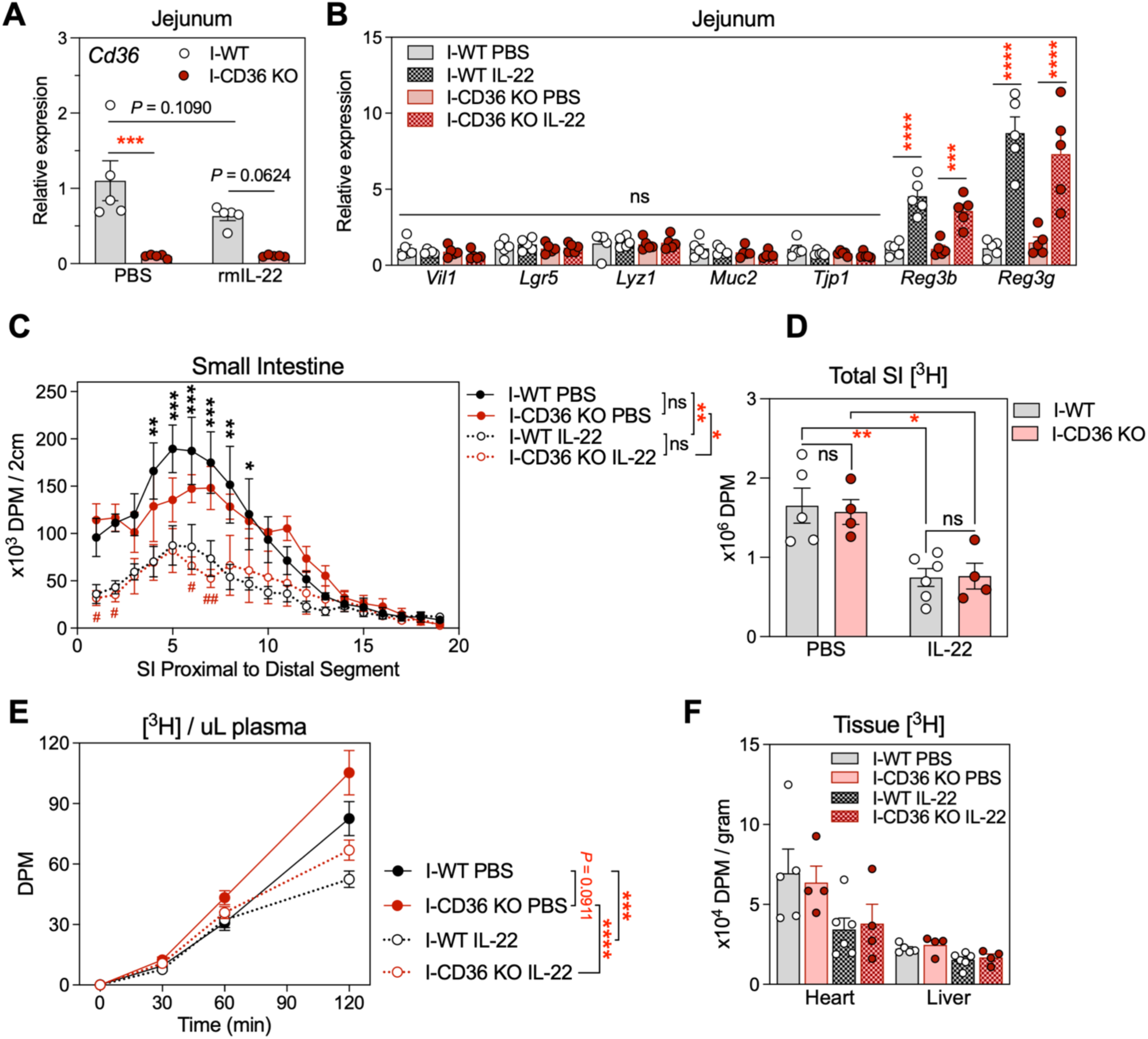
IL-22 suppresses dietary long-chain fatty acid absorption independent of CD36 in vivo. **(A)** *Cd36* expression in jejunum of TAM-induced *Cd36*^F/F^ (I-WT) or *Villin*^CreERT^; *Cd36*^F/F^ (I-CD36 KO) mice, determined by qRT-PCR. Mice were injected with PBS or 1.5 μg recombinant mouse (rm)IL-22 for 1 h. n = 5 mice /group. **(B)** Relative expression in jejunum of I-WT or I-CD36 KO mice IP injected with PBS or 1.5 μg IL-22 for 1 h before [^3^H]-triolein challenge for 2 h, measured by qRT-PCR. n = 5 mice /group. **(C)** Distribution of radioactivity in small intestine (SI) segments from mice as treated in **(B)**. n = 4-6 mice /group. * represents comparison between PBS and IL-22 in I-WT mice; # represents comparison between PBS and IL-22 in I-CD36 KO mice **(D)** Total radioactivity in the SI from mice in **(C)**. n = 4-6 mice /group. **(E)** Kinetics of [^3^H] radioactivity in the plasma of mice as treated in **(B)**. n = 9-10 mice /group. **(F)** Radioactivity in the heart and liver from mice as treated in **(B)**. n = 4-6 mice /group. Data are mean ± s.e.m. Statistical methods: (A), (B), two-way ANOVA with Tukey’s correction; (C), (D), (E), two-way ANOVA or Mixed-effects analysis with Sidak’s correction. ns, p>0.05; *p or #p<0.05; **p or ##p<0.01; ***p<0.001; ****p<0.0001.

We further dissected the relationship between CD36 and IL-22 in the isolated enteroid system (**Figure S5E-F**). When enteroid lines generated from *Cd36*^+/+^ or *Cd36*^-/-^ mice were treated with IL-22, a similar fraction of FA remained unabsorbed in the supernatant compared to PBS control, suggesting that IL-22 reduced in FA uptake independently of *Cd36* expression (**Figure S5G**). Consistent with the *in vivo* tracing results, IL-22 also inhibited direct uptake of [^14^C]-OA-containing micelles in both *Cd36*^+/+^ or *Cd36*^-/-^ enteroids, with no difference observed between genotypes (**Figure S5H**). Thus, despite altering *Cd36* gene expression levels, IL-22-mediated suppression of intestinal FA absorption does not depend on CD36. Additionally, CD36 in IECs appears to be dispensable for the absorption of bolus dietary LCFA (18:1).

### IL-22 signaling represses PPARα target expression and LD dynamics

To explore the mechanistic basis by which IL-22 restrains enterocyte absorptive function, we conducted transcriptomic profiling on isolated villus tip enterocytes from postprandial WT mice treated with vehicle or IL-22. Gene enrichment analysis (GSEA) showed the expected induction in interferon responses (likely due to STAT1 activation), IL-6-JAK-STAT3 signaling, and cell cycle/proliferation pathways in enterocytes treated with IL-22 (**Figure 5A**). On the contrary, IL-22 suppressed fatty acid, bile acid, and heme metabolism genes (**Figure 5A**). Interestingly, transcription factor prediction revealed that rmIL-22 was negatively correlated with PPAR pathway gene expression (**Figure 5B**). PPARs serve as central transcriptional regulators of lipid metabolic programs in multiple organ systems [55]. Genetic ablation of *Ppara* or key target genes (e.g., *Dgat2*, *Mogat2*) markedly attenuates enterocyte intestinal absorption capacity [11, 12, 56–59]. In mature enteroids, IL-22 treatment suppressed the expression of selected PPAR targets, with or without concurrent addition of FAs (**Figure 5C**), including genes necessary for FA reesterification (*Acsl3* and *Dgat2*), lipid droplet (LD) formation (*Cidec* and *Plin2)*, and chylomicron secretion (*Mttp*). IL-22 potently reversed FA-induced upregulation of these PPAR targets in a dose-dependent manner (**Figure 5D**). We also observed reduced PLIN2 and CIDEC protein levels in small intestine epithelium of IL-22-treated WT mice (**Figure 5E**). Thus, IL-22 globally suppressed PPAR target expression.

**Figure 5.**
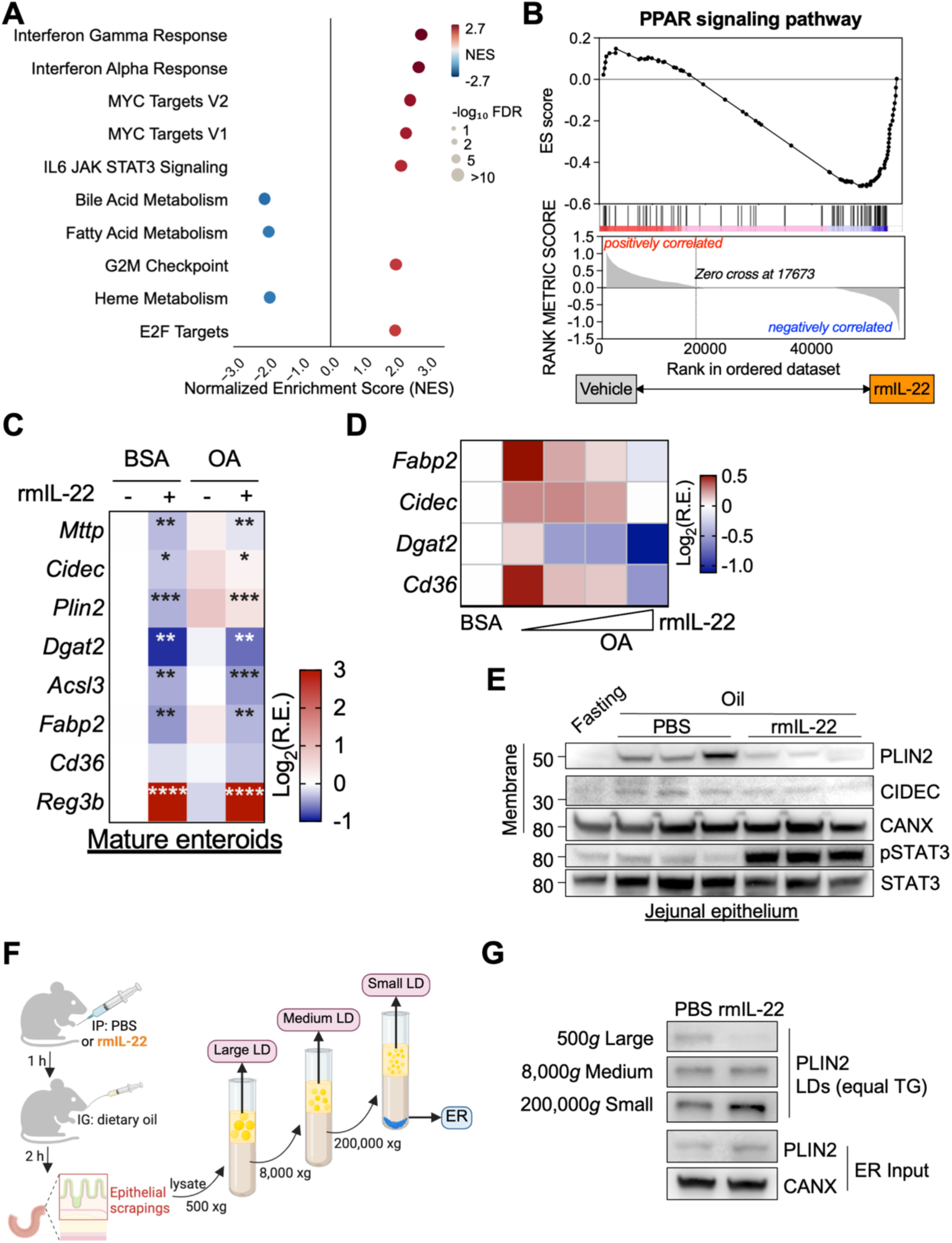
IL-22 reduces PPAR target gene expression in jejunal enterocytes. **(A)** Gene set enrichment analysis (GSEA) comparing the transcriptome of enriched jejunal villi-tip enterocytes in PBS or rmIL-22-treated wild-type mice. n = 3 mice /group. **(B)** GSEA plot showing the enrichment and gene ranking profile comparing dataset in (A) to KEGG-PPAR signaling pathway molecular signature. **(C)** Gene expression by qRT-PCR of wild-type mature enteroids pre-treated with 100 ng/mL rmIL-22 and 400 μM bovine serum albumin (BSA) or BSA-coupled Oleic Acids (BSA-OA). n = 4-7 /group. **(D)** Gene expression by qRT-PCR of wild-type mature enteroids pre-treated with an increasing dose of rmIL-22 (0, 5, 20,100 ng/ml rmIL-22) and then 400μM BSA or BSA-OA. n = 3-6 /group. **(E)** Western blot analysis of jejunal epithelium of wild-type mice injected with 1.5 μg rmIL-22 followed by oil gavage. n = 3 mice /group. **(F)** Schematics of lipid droplet (LD) fractionation from jejunal epithelial scrapings. **(G)** Western blot analysis of PLIN2 density in organelles isolated from jejunal epithelial scrapings of mice treated with IP injection of PBS or 1.5 μg rmIL-22 for 1 h, followed by olive oil gavage for 2 h. Differences in LD size were normalized by equal triglyceride loading.

To determine if IL-22 changes postprandial LD dynamics in the small intestinal epithelium, we fractionated ER and LDs by size from epithelial scrapings (**Figure 5F**) [60], and probed for PLIN2. IL-22 decreased PLIN2 amount per unit of TGs in large, mature LDs, while in nascent LDs and ERs, PLIN2 density appeared higher in IL-22-treated conditions. These observations provide evidence that IL-22 may regulate PLIN2 abundance and localization in cytosolic LDs of enterocytes. Taken together, these data suggest that IL-22 alters PPAR-controlled lipid processing and LD biogenesis machinery in enterocytes during postprandial FA uptake.

### Prophylactic PPARα agonism restores IL-22-induced fat malabsorption

The correlation between reduced PPAR target expression and IL-22 signaling prompted us to test if FA malabsorption in IL-22 treated animals was due to PPAR inhibition. Because the levels of intracellular fatty acids can impact activity of PPAR [61], the observed transcriptional differences could be a consequence, rather than cause of, impaired FA uptake. Given the role of PPARα in FA metabolism and its predominance in the proximal small intestine [9, 11, 12], we sought to test whether increasing its activity with the PPARα-specific agonist Wy14643 (Wy) was sufficient to rescue IL-22-induced FA malabsorption. We first determined the effect of Wy on PPARα target genes in enteroids. Incubation of mature enteroids with Wy rescued the select gene panel that was suppressed by IL-22 (**Figure 6A**). We then applied a short-term, prophylactic oral Wy treatment regimen to WT mice prior to IL-22 administration and [^3^H]-triolein challenge (**Figure 6B**). Wy did not alter body weight or small intestinal length (**Figure S6A-B**). Similar to our findings in enteroids, Wy treatment increased PLIN2 protein levels in SI epithelium compared to Vehicle+IL-22 controls, but did not alter PLIN2 levels in mice without IL-22 administration (**Figure 6B**). DGAT1, which is not a direct PPARα target gene, was not altered by Wy. In IL-22-treated mice, Wy administration increased [^3^H]-triolein uptake across jejunal segments and total [^3^H] uptake compared with vehicle administration, restoring both to a level partially comparable with PBS-injected mice (**Figure 6C-D**). Strikingly, [^3^H] appearance in the blood plasma was fully rescued by Wy treatment (**Figure 6E**), an effect that was also associated with rescue of [^3^H] uptake in the liver and the heart (**Figure S6C**).

**Figure 6.**
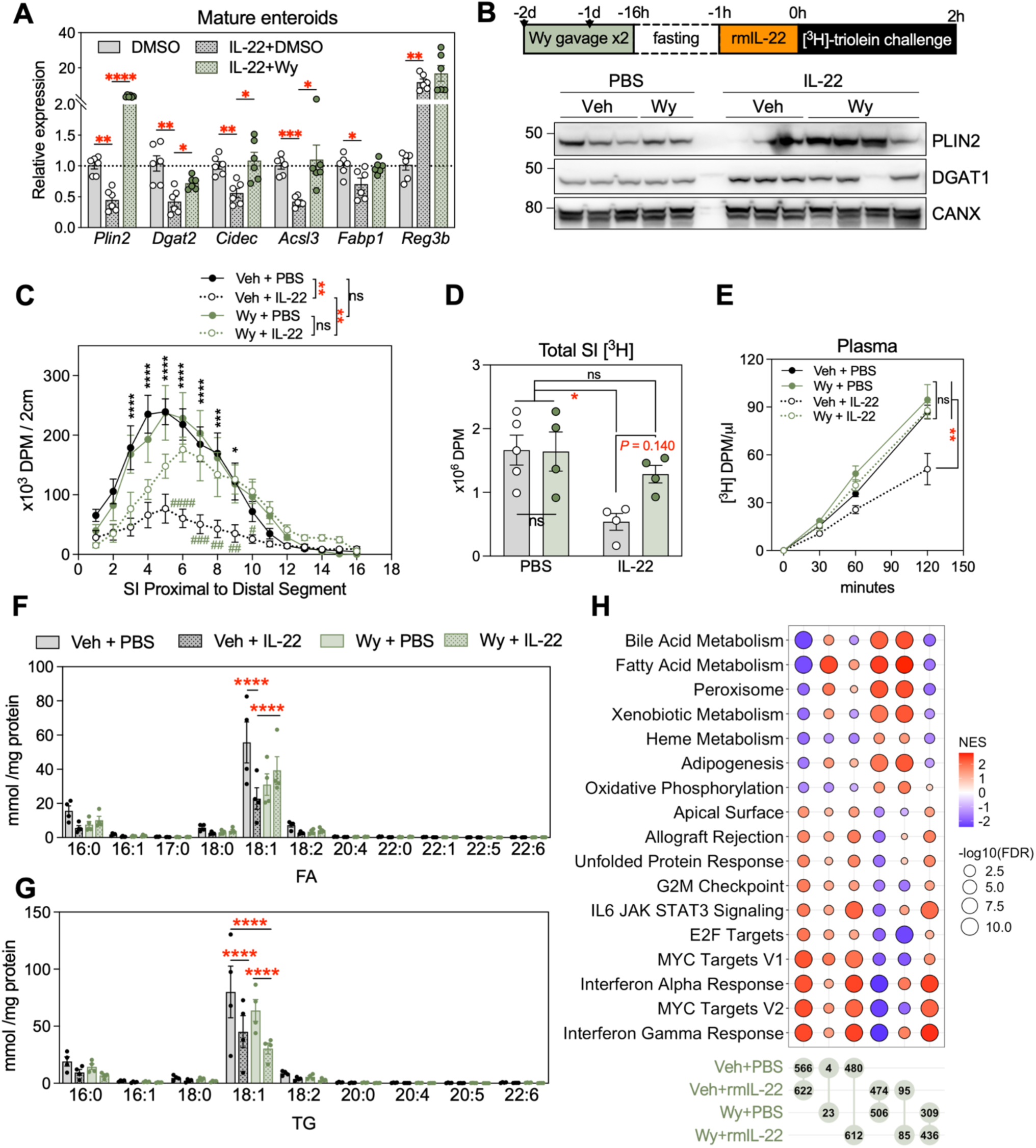
Prophylactic PPARα agonism partially rescues absorption inhibited by IL-22. **(A)** Gene expression by qRT-PCR in wild-type mature enteroids treated with DMSO (Vehicle) or 100 μM Wy14643 overnight, then pre-treated with 100 ng/mL recombinant mouse IL-22 for 30 minutes, followed by BSA-coupled Oleic Acids for 2 h. n=6 from two enteroid lines. **(B)** Western blot analysis of jejunal epithelial scrapings of wild-type mice gavaged with 50 mg/kg body weight of Wy14643 or Vehicle daily for 2 days, then IP injected with PBS or 1.5 μg IL-22 for 1 h, and orally challenged with olive oil for 2 h. n = 2-4 mice /group. **(C)** Distribution of radioactivity in small intestine (SI) segments of wild-type mice after an oral challenge of olive oil containing [^3^H]-triolein for 2 h. Mice were gavaged with 50 mg/kg body weight of Wy14643 or Vehicle daily for 2 days and then IP injected with PBS or 1.5 μg IL-22 before triolein challenge. n = 5 mice /group. * represents comparison between Veh + PBS and Veh + IL-22 conditions; # represents comparison between Veh + IL-22 and Wy + IL-22 mice **(D)** Total radioactivity in the SI from experiments in **(C)**. n = 5 mice /group. **(E)** Kinetics of [^3^H] radioactivity in the plasma of mice as treated in **(C)**. n = 5 mice /group. **(F)** Fatty acid (FA) species from SI epithelial scrapings. Mice were gavaged with 50 mg/kg body weight of Wy14643 or Vehicle daily for 2 days and then IP injected with PBS or 1.5 μg IL-22 before olive oil gavage for 2 h. n = 4 mice /group. **(G)** Triglyceride (TG) species from SI epithelial scrapings of mice as in **(F)**. **(H)** Bubble plot (top) visualizing gene enrichment analysis from RNA-sequencing results of jejunal scrapings from wild-type mice under four treatment groups as in **(F)**. Heatmap indicates normalized enrichment score (NES) and circle size denotes false discovery rate (FDR). In the bottom upset plot, numbers inside linked circles indicate differentially expressed genes comparing two conditions. Mice were treated as in **(F)**. n = 3-4 mice /group. Data are mean ± s.e.m. Statistical methods: (A), individual one-way ANOVA; (C), (D), (E), two-way ANOVA or Mixed-effects analysis with Sidak’s correction. (F), (G), individual two-way ANOVA. ns, p>0.05; *p or #p<0.05; **p or ##p<0.01; ***p or ###p<0.001; ****p or ####p<0.0001.

We further analyzed lipidomics from jejunum of animals treated with a combination of Wy and IL-22. Wy increased 18:1 FA compared to vehicle controls in IL-22-injected mice (**Figure 6F**). Interestingly, TG and DG species remained suppressed in IL-22-injected animals, regardless of Wy treatment (**Figure 6G and S6E**). Despite this, in non-radiolabeled olive oil feeding, prophylactic Wy also normalized the total glyceride levels in jejunal epithelium (**Figure S6D**). These data imply that the major effect of Wy in our experiment was to restore the uptake of FA. Although the levels of DG and TG species detected by lipidomics remained low with Wy+IL-22 treatment, this could be explained by an increased flux of absorbed FAs into chylomicron secretion and catabolism due to PPARα activation (see discussion).

Transcriptional analysis of jejunal epithelium after Wy treatment revealed restoration of metabolic genes that had been suppressed by IL-22. In particular, those enriched in fatty acid and bile acid metabolism and adipogenesis (a gene set mainly consisting of lipogenic, lipid transfer, and lipolysis genes) pathways were increased in the Wy+IL-22 condition compared to Vehicle+IL-22 (**Figure 6H, column 5**). The suppression of FA metabolism genes by IL-22 compared to PBS was ameliorated by Wy (**Figure 6H, column 1 and 6**). PPARα target genes, including *Plin2*, were reduced by IL-22. However, Wy treatment conferred resistance to IL-22-induced transcriptional repression of these genes (**Figure S6F**). Thus, IL-22 blocks intestinal FA uptake and processing through regulation of PPARα or one or more of its target genes. Preemptively boosting the PPARα gene program by pharmacological agonism is sufficient to block IL-22-driven FA malabsorption.

## Discussion

We found that IL-22 acutely signals to mature villus tip enterocytes to alter their lipid uptake capacity and metabolism. We further showed that basal intestinal lipid absorptive capacity can be enhanced by genetic or biologic blockade of IL-22. These findings imply that homeostatic IL-22 signaling restrains lipid absorption in non-inflamed intestines. In light of previous findings that IL-22-deficient animals are highly susceptible to diet-induced obesity [35], our results reveal that enhanced dietary fat absorption could be a major contributor to their propensity to weight gain. Importantly, this acute metabolic effect of IL-22 appears to be intrinsic to mature enterocytes and distinct from its defense and repair roles, which occur over a considerably longer timescale (days to weeks). Prior studies proposed that IL-22-mediated remodeling of epithelial composition reshapes long-term nutrient influx and metabolic disease susceptibility [36, 39]. Our observations prompt the hypothesis that the acute metabolic shift induced by IL-22 in enterocytes prepares the gut for longer term canonical functions of IL-22. Given that villus tip cells simultaneously survey commensals and dietary nutrients, as well as immune instructions, we theorize that this axis is a mechanism to crosscheck host health, intestinal tract environment, and dietary status. Supporting this idea, a recent study showed that peri-weaning colonization of segmented filamentous bacteria creates a critical window that curbs early life obesity through the establishment of IL-22 circuits [62].

Among the common type-3 immune cell derived cytokines we examined, IL-22 appears to be unique in its ability to inhibit FA absorption. IL-10 belongs to the same family of cytokines and supports stem cell expansion and renewal [46], yet surprisingly had no impact on dietary FA uptake. These results imply a distinct cell- and tissue-level circuit engaged by IL-22 and is consistent with its pleiotropic role. Our results also resonate with the finding that in a context-dependent manner, IL-22 can either promote or suppress pathological sequelae of inflammatory bowel diseases [31, 63–65]. Additional animal and disease models would help elucidate how the metabolic states set by IL-22 interact with or balance its pro- or anti-inflammatory functions. Lastly, other IL-10 family members, in particular IL-20 and IL-24, share IL-22RA1 usage and are both highly induced by gut inflammation [66]. Whether they exert similar effects on dietary nutrient uptake remains to be determined.

Unexpectedly, we found that IL-22 suppresses FA absorption in a CD36-independent manner. Intestinal *Cd36* is highly sensitive to local nutrient, microbiota, and immunological changes. Despite these transcriptional correlations, IEC-specific CD36 deficiency did not impair overall intestinal FA absorption and distribution, or the ability of IL-22 to suppress FA uptake. Our results from an inducible CD36-deletion model in healthy adult mice is consistent with prior findings that CD36 whole-body deficient mice have intact intestinal LCFA uptake using a similar radiolabeled FA tracing approach or direct measurements of lipid mass [67–70].

We found that IL-22 globally suppresses PPAR target genes in the small intestine. Consistent with other findings [10–12, 62], PPARα appears to be required for adequate dietary FA absorption. Our comprehensive analysis using tracing, lipidomics, and transcriptomics show that preemptive activation of PPARα largely reverses the phenotypical defects induced by IL-22 at the levels of FA flux and gene expression. Importantly, PPARα agonism renders the intestine insensitive to IL-22 treatment with respect to lipid absorption and processing, but not inflammatory signaling or repair/defense mechanisms. This is consistent with our model that IL-22’s metabolic modulatory function and defense/repair functions may be segregated at spatial or signaling levels. Surprisingly, lipidomics showed that PPARα agonist did not rescue the IL-22-mediated decrease in DGs and TGs at the time point measured. We postulate that this could be due to preferential channeling of the absorbed FAs towards chylomicron secretion, or mitochondrial oxidation and ketogenesis, rather than retention in cytosolic lipid droplets. Indeed, PPARα agonist increased expression of *Cpt1a* and *Hmgcs2* (**Figure S6F**). Nevertheless, agonist treatment rescued IL-22 mediated suppression of [^3^H]-triolein uptake and subsequent label output in chylomicrons, indicating that the PPARα program plays a major role in the effects of IL-22 on fat absorption.

The ability of PPARα agonism to increase lipid absorption is somewhat surprising given that fibrates are used clinically to lower blood triglycerides by increasing tissue clearance and utilization [71, 72]. Our results do not necessarily contradict these findings, because enhanced peripheral catabolism could co-exist with increased dietary lipid uptake. Importantly, PPARα agonist alone did not promote FA absorption and only functioned to counteract impaired FA absorption driven by IL-22. Thus, fibrates or other agonists could be utilized to mitigate inflammation-associated nutritional imbalance while preserving cardiometabolic health.

Our results shed light on how IL-22 can actively restrain dietary fat absorption, a process generally considered to be highly efficient. Our lipidomics and enteroid tracing results showed that IL-22 impacts IEC FA uptake, neutral glycerolipid formation, and subsequent chylomicron output. IL-22-suppressed genes encoding ACSLs, DGAT2, PLIN2, and CIDEC, are collectively involved in rapidly funneling FAs that enter the enterocytes into cytoplasmic LDs or pre-chylomicrons. Deletion of any one of these genes leads to FA malabsorption [56–59, 73–76]. Thus, a plausible theory is that funneling FA into terminal products efficiently decreases intracellular FA concentration, thus maintaining the lumen–epithelium FA gradient to drive continuous FA diffusion into the enterocytes. Our results support the possibility that IL-22 suppresses expression of these key rate-limiting steps and suggests that FA malabsorption could be due to collective loss of their function. Furthermore, restoring the expression of these genes with Wy treatment restored FA uptake. An alternative explanation is that IL-22 specifically inhibits a set of PPAR-target genes required for the FA diffusion step. This could lead to a net reduction in FA influx into downstream products. A limitation of this study is that we are currently not able to distinguish between the two possibilities, and additional molecular studies are required.

Overall, our results support a model that IL-22 acts directly on the small intestinal absorptive enterocytes and blocks intestinal FA uptake and processing through regulation of PPARα and its target gene expression. *Cd36*, a PPARα target gene that is widely considered a mediator of immune-driven metabolic responses, is not directly responsible for this suppression in vivo. However, preemptively boosting the PPARα program is sufficient to rescue IL-22-associated FA malabsorption. These studies further establish the cellular and molecular targets of this therapeutically relevant, pleiotropic cytokine and present a pharmacological opportunity to finetune nutrient uptake in the context of inflammation and dysbiosis.

## Acknowledgments

We thank all members of the Tontonoz, Tarling-Vallim, and A. Nguyen labs at UCLA for helpful advice and discussions and for sharing reagents and resources. We thank Dr. Omer Yilmaz (Koch Institute for Integrative Cancer Research at MIT) for sharing resource material. We also thank the UCLA CNSI Microscopy Core, Lipidomics Core and Kevin Williams, PhD, and UCLA Broad Stem Cell Flow Cytometry Core for their service and experimental optimizations. Graphical abstract was created in BioRender: Gao, Y. (2026) https://BioRender.com/xnpqplv; Gao, Y. (2026) https://BioRender.com/d8nzfi8.

## Funding sources

This work was supported by National Institutes of Health (NIH) grants R01 DK126779 and R01 HL175773 (P.T.); Damon Runyon Foundation/The Mark Foundation Postdoctoral Fellowship DRG-2424-21 and NIH Pathway to Independence Award K99 DK138289 (Y.G.); NIH–National Center for Advancing Translational Sciences UL1TR001881 core voucher grant (Y.G., P.T.); American Heart Association Postdoctoral Fellowship 903306 (J.P.K.); CDI NIH K12 Junior Faculty Career Development Grant (1K12HD111040), Today’s and Tomorrow’s Children Fund Bridge Grant, and UCLA David Geffen School of Medicine Office of Physician Scientist Career Development Bridge Grant (E.W.); University of California, San Diego (UCSD)–UCLA Diabetes Research Center P30 (DK063491) (E.W., P.T.); American Heart Association Postdoctoral Fellowship 18POST34030388 and UCSD-UCLA Diabetes Research Center P30 (DK063491) (X.X.); American Heart Association Career Development Award (26CDA1608262) and NIH Mentored Research Scientist Development Award K01 (DK146204) (K.E.J.); American Heart Association Postdoctoral Fellowship 23POST1027263 (L.C.); UCLA Pulmonary and Critical Care Medicine Scientist Training Program (PCCM-STP) (T32HL072752 (R.L.); American Diabetes Association Postdoctoral fellowship 1-19-PDF-043-RA and Ermenegildo Zegna Founder’s Scholarship 2017 (A.F.); NIH grant R01 DK138340 (T.Q.d.A.V.).

## Author Contributions

Conceptualization: Y.G., J.P.K., P.T.; Methodology: Y.G., J.P.K., E.W., A.H.B., L.C.; Software: Y.G., A.H.B.; Validation: Y.G., J.P.K., A.H.B., L.C., L.F., D.H.C.; Formal analysis: Y.G., J.P.K., A.H.B.; Investigation: Y.G., J.P.K., E.W., X.X., L.C., R.L., A.F., L.F., D.H.C.; Resources: K.J., M.G.M., T.Q.d.A.V.; Data Curation: Y.G., J.P.K., A.H.B.; Writing – original draft: Y.G.; Writing – review & editing: Y.G., J.P.K., P.T.; Visualization: Y.G., A.H.B.; Supervision: Y.G., P.T.; Project administration: Y.G., T.Q.d.A.V., P.T.; Funding acquisition: Y.G., P.T.

## Supplemental Figures

**Figure S1.**
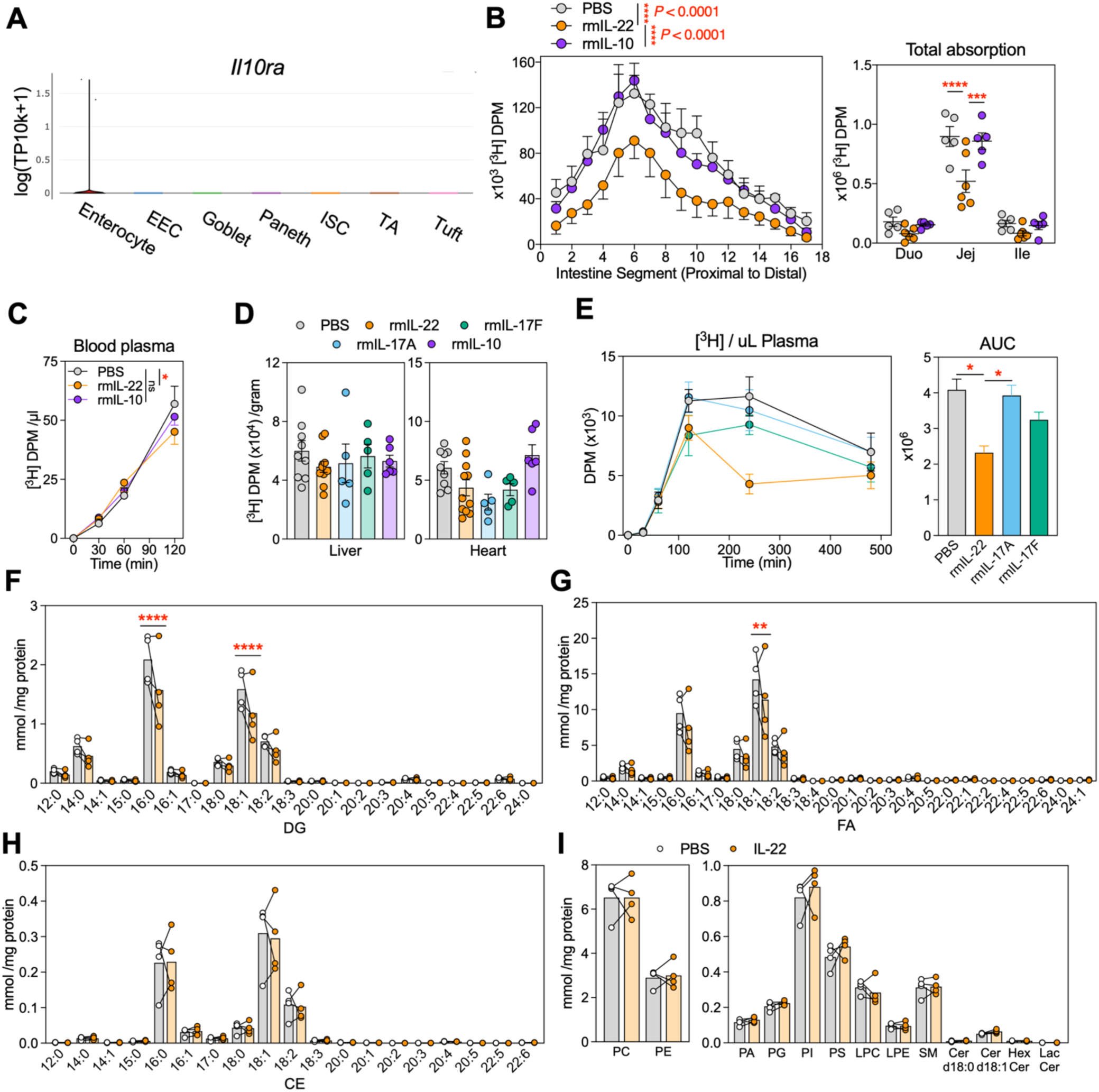
IL-22 but not IL-10 acutely inhibits dietary fatty acid absorption in vivo. **(A)** Single-cell expression level of *Il10ra* in small intestine epithelial types, data reanalyzed from previously published single cell RNA-seq (GSE334093). **(B)** Distribution of radioactivity in small intestine (SI) segments of wild-type mice after an oral challenge of olive oil containing [^3^H]-triolein for 2 h. Mice were intraperitoneally (IP) injected with PBS or 1.5 μg recombinant mouse (rm) IL-22 or IL-10 1 h before triolein challenge. n = 5-6 mice /group. rmIL-10 treatment was performed alongside PBS control and IL-22 treatment as shown previously in [41]. Right: total absorption. **(C)** Kinetics of [^3^H] radioactivity in the plasma of mice in **(B)**. **(D)** Radioactivity in the heart and liver compiled from experiments in **(B)** and Figure 1B. n = 5-6 mice /group. **(E)** Accumulation of [^3^H] radioactivity in the plasma following intraperitoneal injection of Poloxamer-407. Wild-type mice were intraperitoneally injected with PBS or 1.5 μg recombinant mouse (rm) IL-22, IL-17A, or IL-17F 1 h before a challenge of olive oil containing [^3^H]-triolein. n = 2-5 mice /group. Right: Area under the curve (AUC) of the plasma [^3^H] accumulation. **(F-I)** Quantifications of diacylglycerol (DG) **(F)**, free fatty acids (FA) **(G)**, cholesteryl esters (CE) **(H)**, and other lipid species **(I)** in SI epithelial scrapings from the same experiment as in Figure 1H. Lipid classes were measured by shotgun lipidomics. n = 4 mice /group.

**Figure S2.**
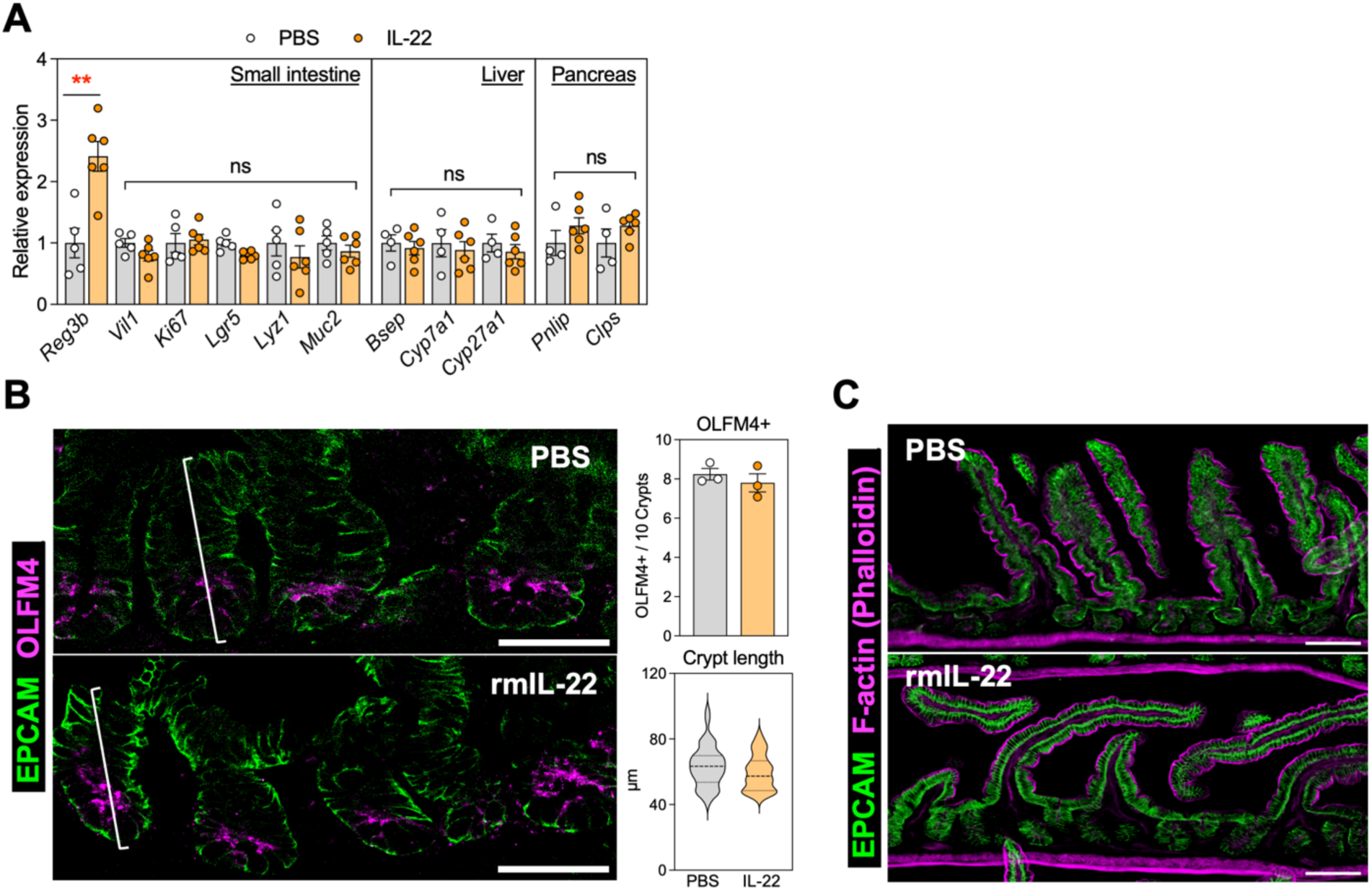
Acute IL-22 treatment minimally impacts villi and crypt landscape, or extra-intestinal FA processing mechanisms. **(A)** Gene expression in SI epithelial scrapings, liver, or pancreas of wild-type mice treated with PBS or 1.5 μg IL-22 for 1 h. n= 5-6 mice /group. **(B-C)** Immunofluorescent staining of crypt stem cells (OLFM4) and F-actin (Phalloidin) in jejunum cross sections from wild-type mice after an oral challenge of olive oil for 2 h. Mice were intraperitoneally injected with PBS or 1.5 μg IL-22 before oil challenge. **(B)** right: The frequency of OLFM4+ crypts and the length of the crypts are quantified. n=3 mice /group.

**Figure S3.**
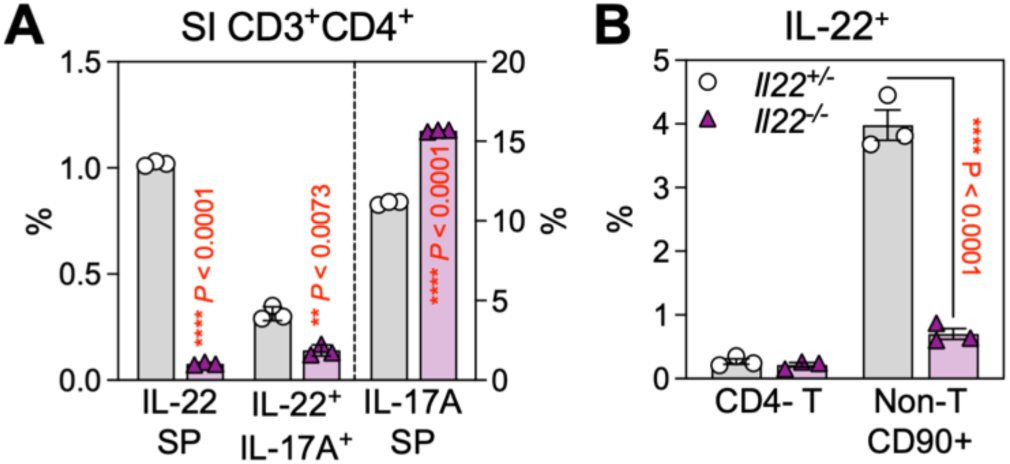
Characterization of small intestine immune cytokine profile in the IL-22 global knockout mice. **(A-B)** Percentage of IL-22 and/or IL-17A-producing populations in the small intestine (SI) lamina propria CD4 T cells (CD3^+^CD4^+^), non-CD4 T cells (CD3^+^CD4^-^), or Non-T lymphocytes (CD3^-^CD90^+^), determined by intracellular cytokine staining. n=3 mice /group.

**Figure S4.**
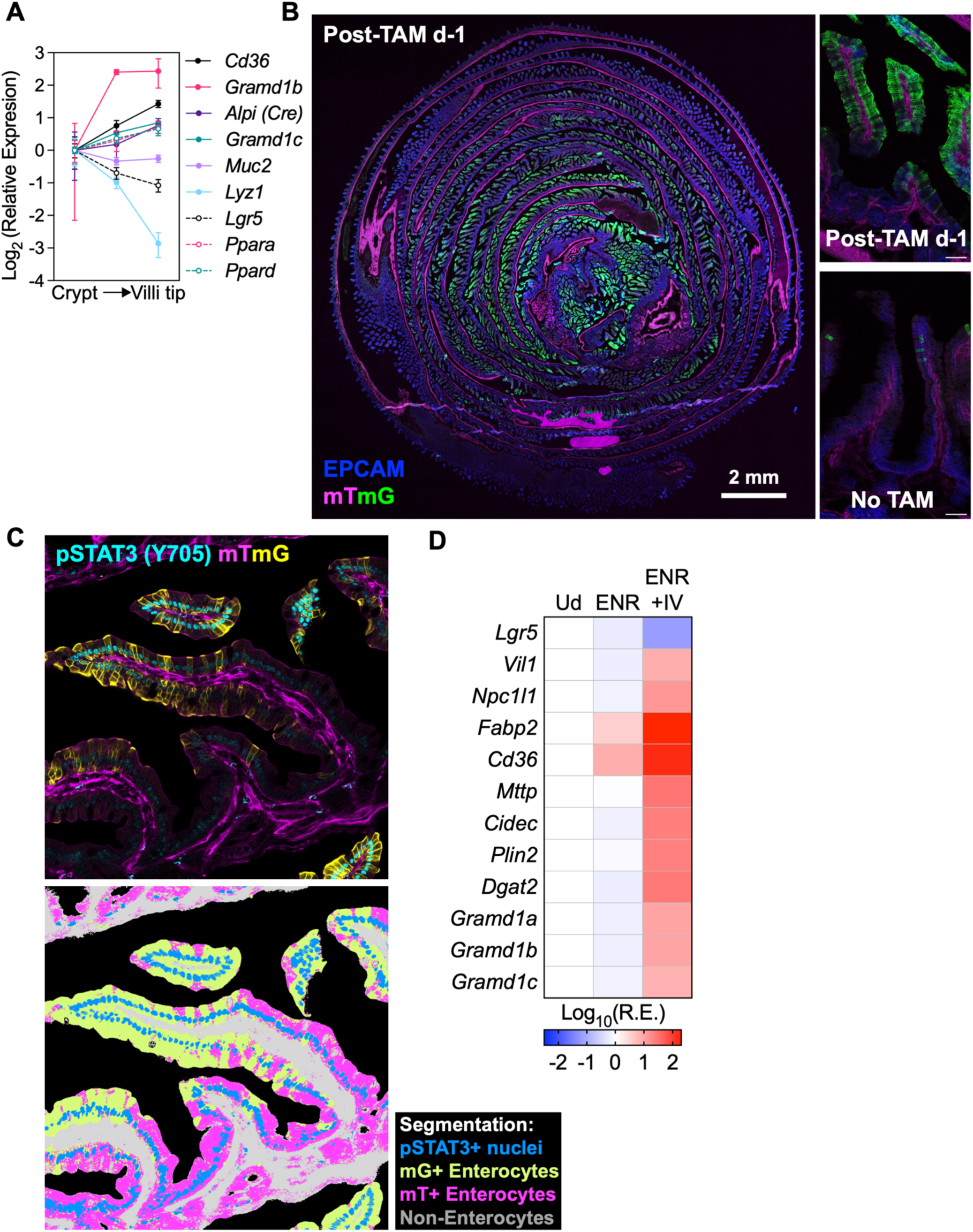
Lineage-tracing and enteroid models to study IL-22 signaling in FA absorption. **(A)** Quantitative RT-PCR analysis genes of enriched fractions of villus tip to crypt epithelial cells. Mice were fasted for 16 h and then gavaged with olive oil for 2 h. n = 3 mice. **(B)** Validation of *Alpi*^CreERT^; *Rosa^mTmG^* mice. Mice were gavaged with 1 mg tamoxifen (TAM) per day for 5 days, and the small intestine was harvested one day after the last tamoxifen injection. Left, *en face* staining of the entire small intestine cross-section. Center of the roll represents the proximal small intestine. Right, high-magnification images showing the jejunal villi region. **(C)** An example of machine-learning based image segmentation for quantifying nuclear pSTAT3 in mG^+^ mature enterocytes and mT^+^ enterocytes. **(D)** Gene expression of mature enterocyte signature and lipid handling proteins in jejunal organoids that were in an undifferentiated state (Ud), or differentiated by EGF+Noggin+R-spondin 1 (ENR) or EGF+Noggin+R-spondin-1+IWP2+Valproic acid (ENR-IV).

**Figure S5.**
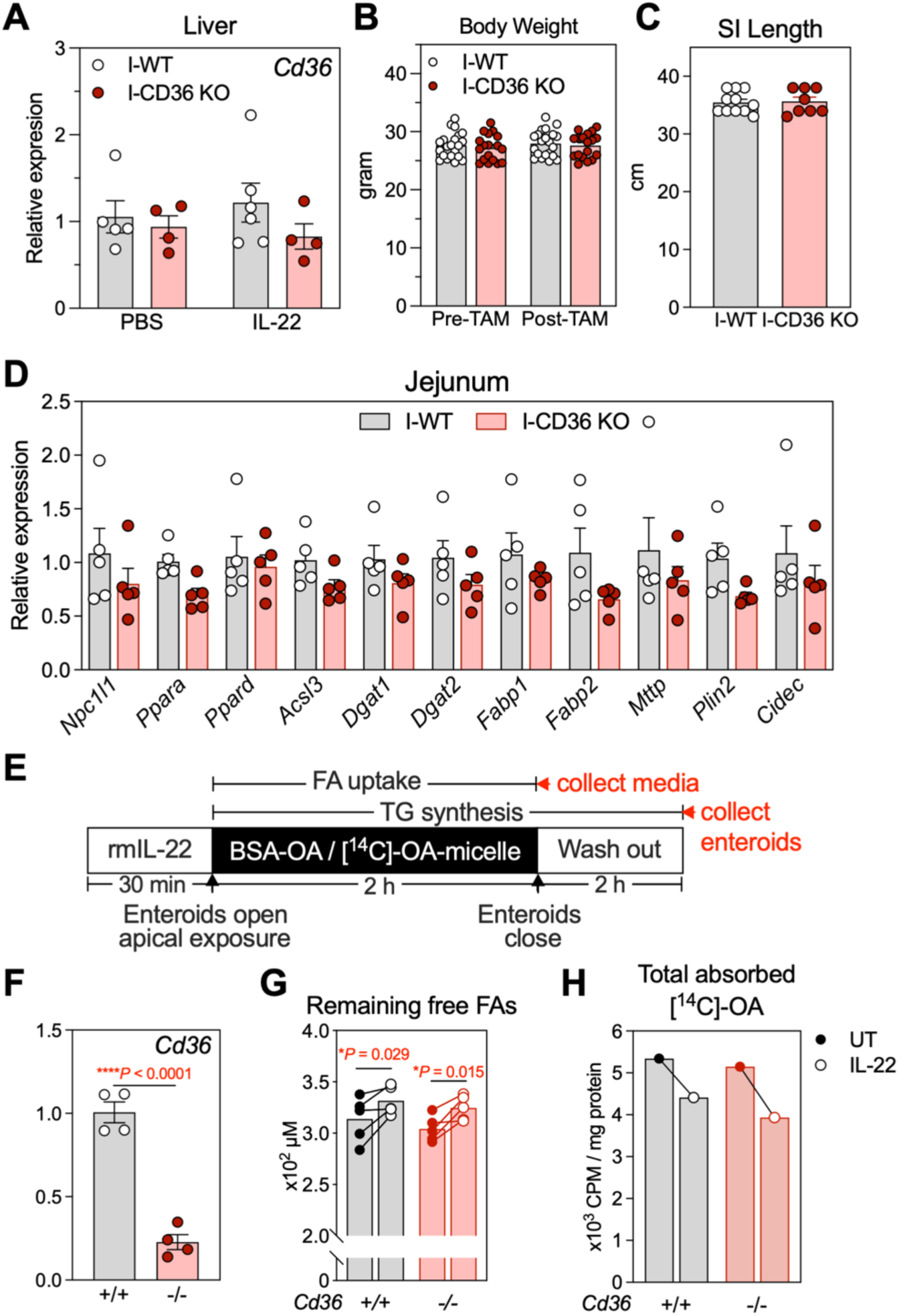
IL-22 reduces fatty acid absorption independent of CD36. **(A)** *Cd36* expression in the liver of TAM-induced *Cd36*^F/F^ (I-WT) or *Villin*^CreERT^; *Cd36*^F/F^ (I-CD36 KO) mice, determined by qRT-PCR. Mice were injected with PBS or 1.5 μg IL-22 for 1 h. n = 4-5 mice /group. **(B)** Body weight of I-WT or I-CD36 KO mice pre- and 7-10 d post-tamoxifen (TAM) induction. n = 8-11 mice /group. **(C)** Length of small intestine (SI) of I-WT or I-CD36 KO mice 10 d post-tamoxifen (TAM) induction. n = 18-21 mice /group. **(D)** Gene expression of dietary lipid absorption and processing genes in jejunum tissue of I-WT or I-CD36 KO mice 10 d post-tamoxifen (TAM) induction, measured by qRT-PCR. n = 5 mice /genotype. **(E)** Schematic graph of radiolabeled or non-radiolabeled fatty acid (FA) uptake assay in mature enteroids. BSA, bovine serum albumin; OA, oleic acid; TG, Triglycerides. **(F)** Validation of *Cd36* expression in *Cd36^+/+^* and *Cd36^-/-^* jejunal enteroids. n = 4 /genotype. **(G)** Unabsorbed free fatty acids in the media of *Cd36^+/+^* or *Cd36^-/-^* jejunal enteroids treated as in **(E)**. n = 5 /group. **(H)** Total [^14^C]-OA uptake in *Cd36^+/+^* or *Cd36^-/-^* jejunal enteroids, normalized to protein inputs. Enteroids were pre-treated with PBS or 100 ng/mL IL-22 for 30 minutes before treating with [^14^C]-OA-containing micelles as shown in **(E)**.

**Figure S6.**
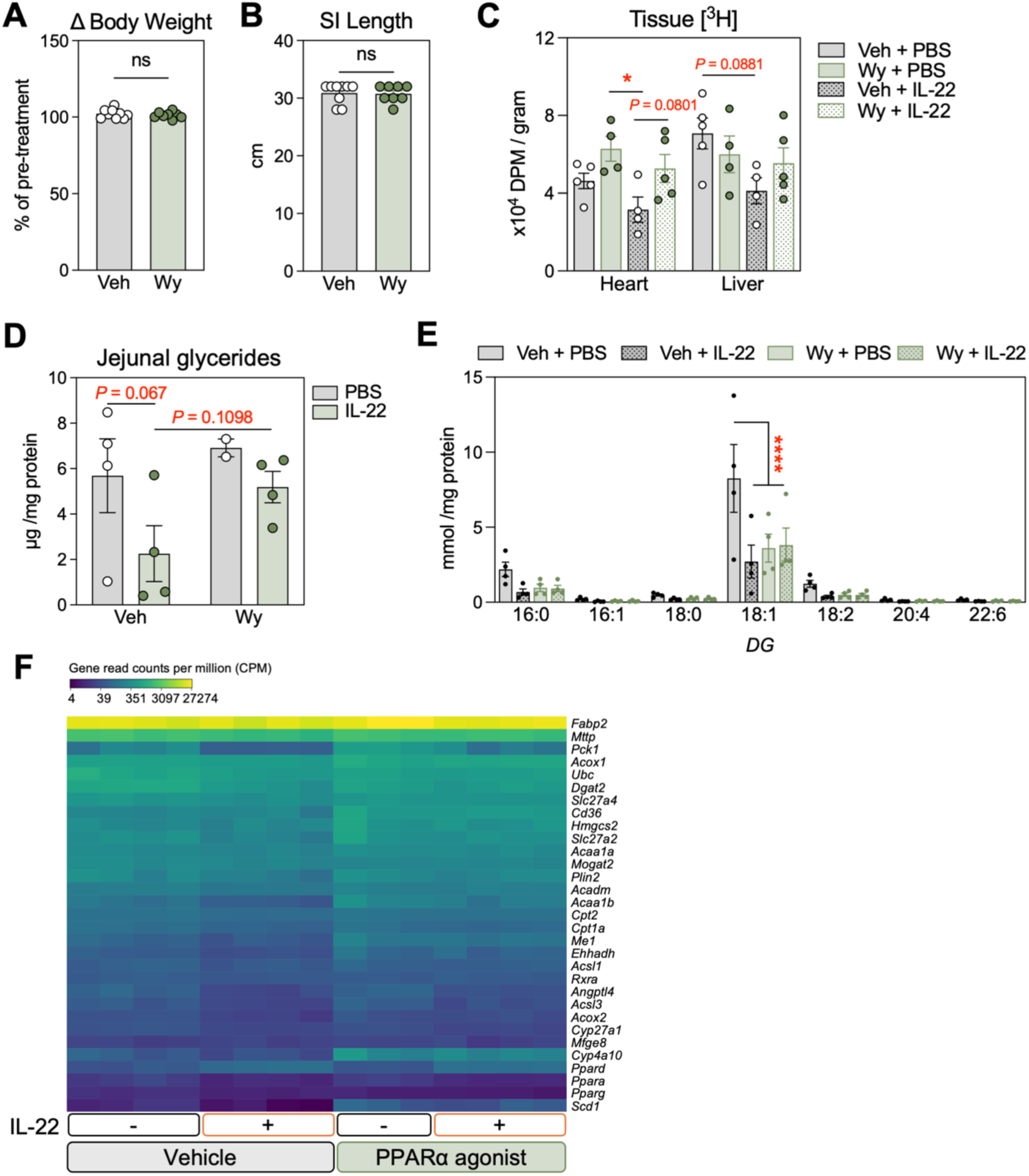
PPARα agonism partially restores IL-22-induced dietary fatty acid malabsorption. **(A-B)** Percentage of body weight change comparing pre- and post-Wy treatment **(A)** and small intestine length **(B)** of wild-type mice treated as in Figure 6C-D. n = 8-9 mice /group. **(C)** Radioactivity in the heart and liver from wild-type mice treated as in Figure 6C-D. n = 4-5 mice /group. **(D)** Total glycerides level in jejunal scrapings measured from gavaged with 50 mg/kg Wy14643 for 2 days, then IP injected with PBS or 1.5 μg IL-22 for 1 h and orally challenged with olive oil for 2 h. n = 2-4 mice /group. **(E)** Diacylglycerol (DG) species from SI epithelial scrapings in experiment in Figure 6F-G. n = 4 mice /group. **(F)** Heatmap showing the gene expression (read count per million) of lipid handling and PPARα target genes from RNA-sequencing experiment in Figure 6H. n = 3-4 mice /group.

## Notes

### Competing Interest Statement

The authors have declared no competing interest.

